# Loss of CFTR disrupts host-microbial regulation of colonic mucin sialylation and mucus barrier function

**DOI:** 10.64898/2026.11.30.770279

**Authors:** Hannah J. McIntire-Ray, Covenant F. Adeboboye, Katherine L. Adriatico, Luke I. Jones, Michelle Rose, Micaiah Wetzold, Stefanie Krick, Susan Birket, Craig L. Maynard, Jarrod W. Barnes

## Abstract

Cystic fibrosis (CF) is a genetic diseased based in mutations of the *CF Transmembrane Conductance Regulator* (*CFTR*). It is associated with persistent gastrointestinal (GI) complications despite advances in CFTR modulator therapies. While *Cftr*-deficiency results in impaired ion transport and mucus dehydration in multiple organs, its effects on colonic mucus barrier integrity and host-microbe interactions remain incompletely understood. Using a *Cftr^-/-^* rat model, we investigated the impact of *Cftr*-deficiency on both the host and microbiome. *Cftr*-deficiency was associated with reduced mucin sialylation, altered mucus architecture, and impaired barrier function. These changes were accompanied by dysbiosis of mucus-associated microbiota characterized by reduced α-diversity, altered community composition, and enrichment of mucin-degrading glycosidases, particularly GH33, which coincided with increased mucus-associated sialidase activity. Transcriptomic analysis revealed dysregulated inflammatory and mucosal-defense pathways, while bacterial encroachment indicated loss of barrier integrity. Expression of the inflammatory mucin, Mucin-5AC, was increased in *Cftr*-deficient colons but absent in wild-type controls. Together, these findings identify loss of mucin sialylation as a key host-microbial interface linking *Cftr*-deficiency to mucus remodeling, microbial dysbiosis, and mucus barrier integrity. This work highlights mucin glycan preservation as a potential therapeutic strategy that extends beyond correction of ion transport defects in the CF GI tract.

**Graphical Abstract:** 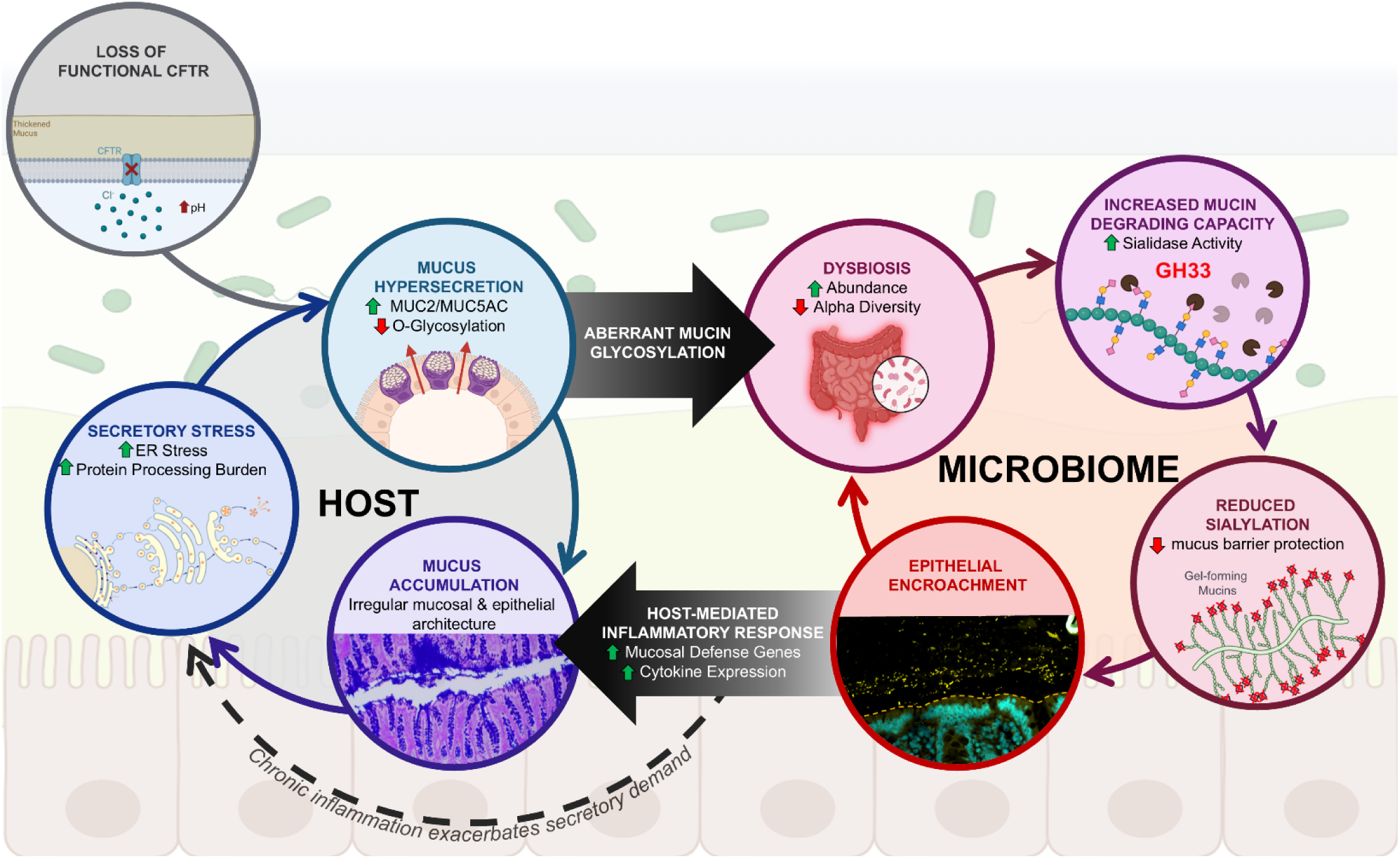

## Introduction

Cystic fibrosis (CF) is a genetic disorder caused by dysfunctional mutations in the *Cystic fibrosis transmembrane conductance regulator (Cftr)* gene^1^. Defective CFTR function leads to loss of ion homeostasis across epithelial surfaces, resulting in a multisystem disease, including the accumulation of thick, obstructive mucus in the airways and other organs such as the gastrointestinal (GI) tract. Most of the recent and current research has been focused on aberrant airway mucus and its role in airway inflammation, increased susceptibility to infection in the lungs, and impaired pulmonary function^2,3^. The development of highly effective modulator therapies (HEMT), which restore CFTR function through small-molecule correctors and potentiators, has substantially reduced airway obstruction and improved lung function in eligible people with CF (pwCF), shifting the clinical landscape toward an aging CF population and highlighting the need to better understand the role of co-morbidities in long-term health outcomes^4,5^.

CFTR deficiency has also been found to cause intrinsic epithelial defects in both the small and large intestine^1,6,7^. Most notable is the impact on epithelial polarity, barrier integrity, and stem-cell behavior in addition to mucus dehydration and accumulation^8,9^. These abnormalities are shown to drive microbial dysbiosis and chronic inflammation in the intestinal epithelium^7,8,10^. Despite HEMT, pwCF still have a near 5-6 fold increase in colorectal cancer (CRC) risk and a majority of pwCF still experience GI complications, including distal intestinal obstructive syndrome (DIOS) and/or constipation^8,11–14^. Many, if not all, require chronic laxative use to alleviate GI symptoms associated with epithelial and mucosal dysfunction^14,15^. Together, these persistent GI complications underscore the need for new therapies that target chronic inflammation, mucus dysfunction, and impaired gut barrier integrity in the colon.

Mucus is primarily composed of mucins, large heavily O-glycosylated glycoproteins that provide structural and protective functions at epithelial surfaces^16–19^. Mucus composition and hypersecretion, in the context of the major airway mucin (i.e. MUC5B and MUC5AC), are notable in CF and other muco-obstructive airway diseases^2^. Numerous studies have demonstrated altered MUC5B secretion and aberrant glycosylation patterns in CF^20–24^, while MUC5AC hypersecretion is more associated with inflammatory airway remodeling^25^. Mucin processing in the cis- to trans-golgi system, namely its glycosylation, is critical for maintaining proper hydration and expansion of mucin polymers within the mucus network^26,27^. In particular, sialylation, the addition of negatively charged terminal sialic acid residues, contributes to the electrostatic interactions required for efficient mucin expansion following secretion^28–30^. Our group has previously demonstrated the importance of sialylation in the regulation of MUC5B structure and compaction^31^. While the importance of GI mucins, predominantly MUC2, in CRC, ulcerative colitis (UC), and other inflammatory GI conditions have been extensively studied^32–34^, the evaluation of mucin composition and glycosylation is lacking in the context of CF GI disease.

Within the GI tract, sialylation plays a key role in maintaining host-microbe and mucosal homeostasis. Sialylated mucins can limit microbial utilization of mucus as a nutrient source, thereby helping preserve the integrity of the mucus barrier^35,36^. Loss of mucin sialylation has been shown to be pathologic, impacting bacterial encroachment, epithelial damage, and increased intestinal inflammation in GI disease and aging models^32,35,36^. Moreover, many intestinal bacteria express glycosidases, including sialidases, that remove sialic acids and promote mucus degradation^37–40^. However, the role of reduced mucin sialylation on bacterial encroachment, chronic inflammation, and epithelial damage in the CF gut has not been determined. Here, we propose that reduced mucin sialylation is a central mechanistic link between host-derived mucus defects and microbial dysbiosis in CF. CFTR loss promotes mucus hypersecretion, accumulation, and aberrant mucin glycosylation, fostering a mucin-degrading microbial community that further depletes mucin sialylation, weakens barrier integrity, and drives epithelial encroachment, inflammatory signaling, and chronic secretory stress.

## Results

### Epithelial and mucosal architecture is distinctly affected in the Cftr^-/-^ Rat GI Tract

To determine the impact of CFTR deficiency on epithelial and mucosal architecture in the colon, we evaluated 8- to 11-month-old *Cftr*^-/-^ and wild-type (WT) rats for features of mucus accumulation, epithelial dysplasia, and inflammation. Histopathological evaluation of *Cftr*-deficient rats demonstrated an increase in alcian blue-periodic acid Schiff’s (AB-PAS) staining, denoting an increase in mucus accumulation throughout the colon (**Fig. 1A-B**). Notably, there was an increase in AB-PAS staining of mucus within serrated lesions of the colon in *Cftr^-/-^* compared to WT (red star; **Fig. 1C**). Crypt dilation was also frequently observed. H&E staining further identified immune cells in the mucus, not observed in WT (black arrows; **Fig. 1C**). A composite histopathological scoring assessment, which calculates inflammatory cell infiltration, epithelial damage, and atypical mucosal hyperplasia/dysplasia^41^ (**Supp. Table 1**), was higher in the *Cftr*-deficient colons compared to WT (**Fig. 1D**). Moreover, while not factored into the histopathology score, goblet cell hypertrophy (**Fig. 1E**) and hyperplasia (**Fig. 1F**) were found throughout the proximal and distal colon. Altogether, these data suggest that CFTR deficiency promotes marked changes in colonic epithelial and mucosal architecture, including immune cell infiltration and mucus production.

**Figure 1:**
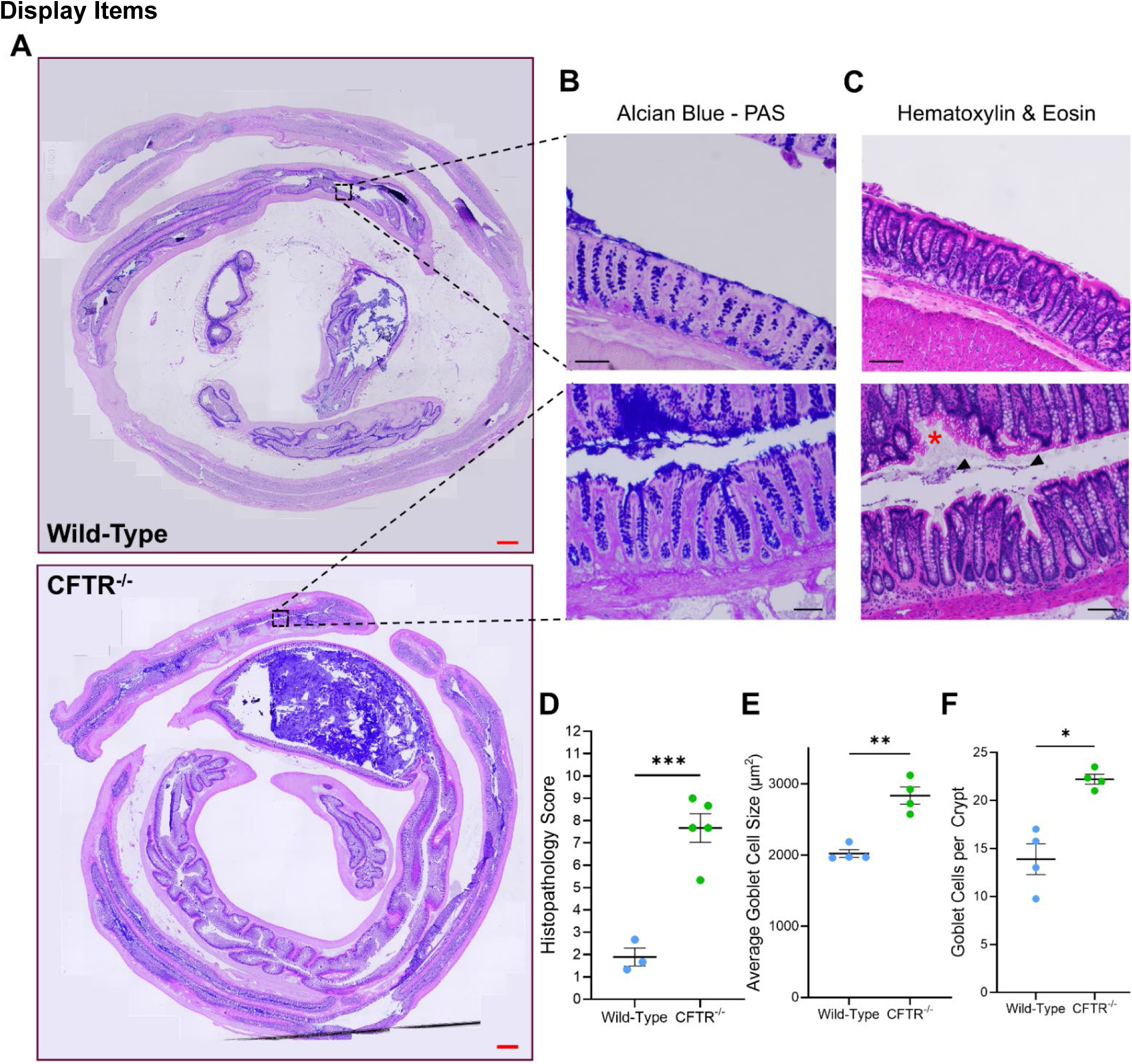
Histopathological analysis of Cftr^-/-^ rats highlights disrupted mucosal architecture and immune cell infiltration. (A) Entire rat colon from WT and Cftr^-/-^ rats stained in AB-PAS (Scale bar in inset micrographs = 1 nm; magnification ×4). Representative amplified images of luminal regions, highlighting mucus accumulation and goblet cell size/abundance in (B) AB-PAS and immune infiltration and epithelial alterations in (C) H&E (Scale bar in inset micrographs = 100 µm; magnification ×10). (D) Histopathology score based on H&E slides from WT (N=3 rats) and Cftr^-/-^ (N=5 rats). Quantitation of (E) goblet cell diameter and (F) goblet cell abundance per crypt WT (N=4 rats) and Cftr^-/-^ (N=4 rats). (D-E) Each data point is an average of three regions per slide with 3-4 slides for WT and 4-5 slides for Cftr^-/-^. Each slide is from a different animal. Data are presented as mean ± sem. Statistical significance was determined by Student’s t-test. *P < 0.05, **P < 0.01, **P < 0.001; NS, not significant.

### CFTR Deficiency Promotes Pro-Inflammatory and Mucus-Related Transcriptional Changes in the Colon

To define molecular alterations in the colon, bulk RNA sequencing was performed on WT and *Cftr*^-/-^ rats. Principal component analysis demonstrated clear separation between WT and *Cftr*^-/-^ colon samples, with PC1 and PC2 accounting for 43.5% and 19.1% of the total variance, respectively, indicating distinct transcriptional profiles associated with *Cftr*-deficiency (**Fig. 2A**). Differential expression analysis identified 204 significantly up-regulated and 957 significantly down-regulated genes (adjusted p < 0.05, |log2FC| > 1; **Supp. Table 2**). Among the top differentially up-regulated transcripts were several pro-inflammatory mediators, including *Il1α*, *Cxcl9*, *Cxcl10*, and *Tnf* (**Fig. 2B**). Unsupervised hierarchical clustering of the top differentially expressed genes revealed WT and *Cftr*^-/-^ transcriptional profiles, indicating consistent disease-associated gene expression changes across animals (**Fig. 2C**).

**Figure 2:**
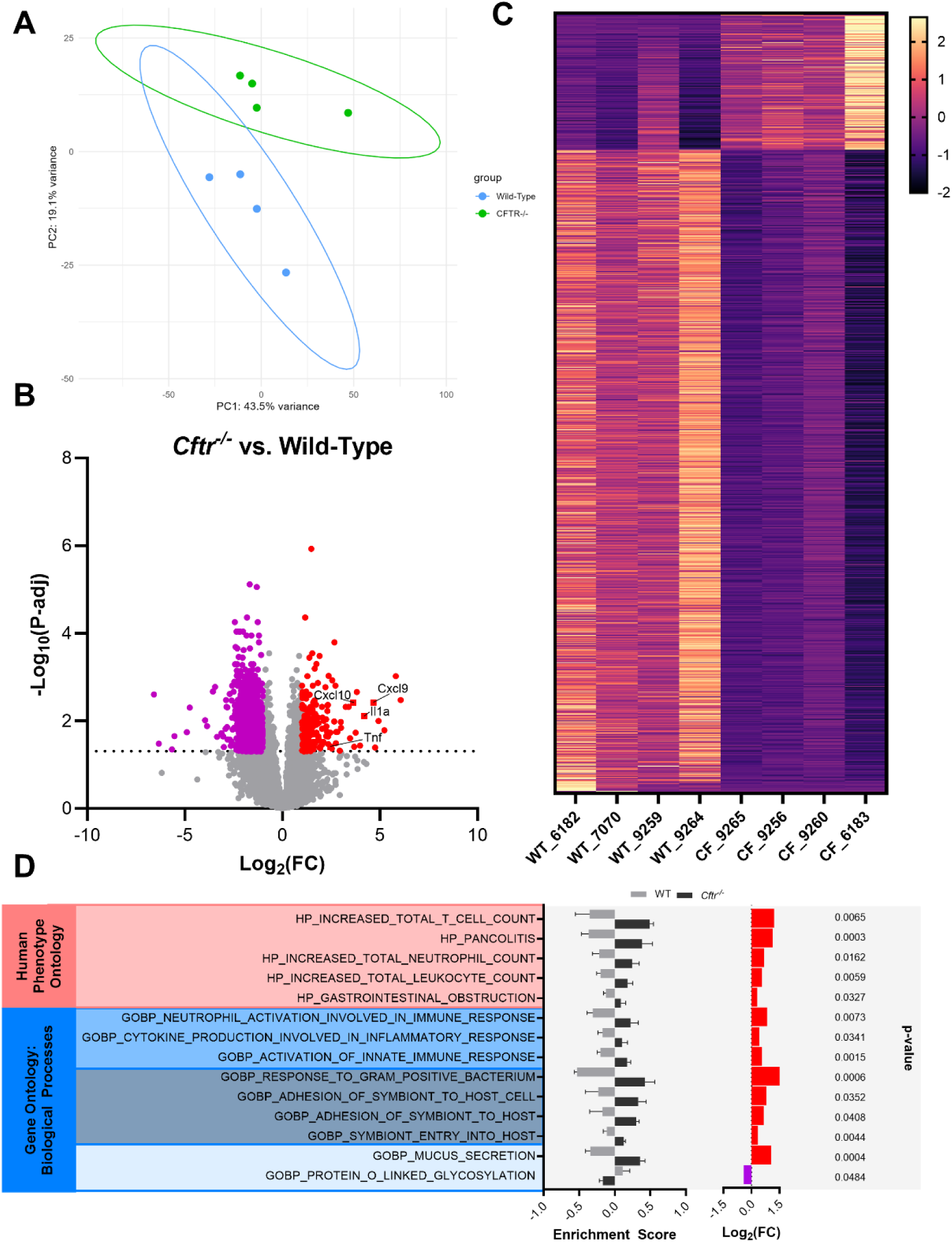
Bulk RNA-sequencing GSEA pathway enrichment analysis elucidates major upregulation of inflammatory pathways in the CFTR^-/-^ colon. (A) Principal component analysis of WT (blue) and CFTR^-/-^ (green) colon transcriptome. (B) Differential expression of significantly up-regulated genes (red) and down-regulated genes (purple) in CFTR^-/-^ rats compared to WT. (C) Heatmap of significantly up- and down-regulated genes. (D) Human Phenotype Ontology GSVA analysis with significant pathways. (E) Gene Ontology (GO) biological processes GSVA significant pathways related to immune-cell, response to bacteria, and mucus.

To identify biological pathways altered in *Cftr*-deficient colons, gene set enrichment analysis (GSEA) was performed using the Gene Ontology (GO) database. Significantly enriched (adjusted p < 0.05) inflammatory gene sets are clustered based on overlapping gene profiles and highlight key transcriptional changes involved with cytokine production/regulation and immune system responses (**Supp. Fig. 1**). To assess animal-to-animal variation in disease signatures, gene set variation analysis (GSVA) was conducted using the Human Phenotype Ontology (HPO) and GO biological process (GOBP) database. HPO-based analysis revealed significant enrichment of gene signatures associated with increased immune cell counts, pancolitis, intestinal obstruction, and bacterial infections, indicating that *Cftr*-deficient colons exhibit transcriptional features that overlap with inflammatory and GI disease phenotypes (**Fig. 2D**). *Cftr*^-/-^ rats also exhibited increased enrichment of GOBP associated with intestinal inflammation, immune cell activation, and host responses to bacteria (**Fig. 2E**). Notably, gene sets related to mucus secretion were enriched, whereas O-glycosylation-associated gene sets were reduced. This was accompanied by decreased expression of multiple sialyltransferases, consistent with a global reduction in host mucin sialylation (**Supp. Fig. 2**). Collectively, these transcriptomic data reveal a prominent inflammatory signature in *Cftr*-deficient colons accompanied by increased mucin secretory programs and reduced glycosylation-associated pathways.

### CFTR Deficiency Alters Colonic Mucin Composition and Glycoform Distribution

Given the transcriptomic changes in mucus-related pathways, we next evaluated mucin composition in the large intestine. Native-charge agarose-polyacrylamide gel electrophoresis (AgPAGE) revealed a distinct charge distribution of the major intestinal gel-forming mucin, Mucin-2 (MUC2), in *Cftr*-deficient animals (**Fig. 3A**). Quantification of total MUC2 demonstrated a significant increase in *Cftr^-/-^* colons relative to WT controls (**Fig. 3B**). However, the abundance of high-charged (HC) MUC2 glycoforms, identified by greater migration through the gel, was markedly reduced relative to low-charge (LC) glycoforms (**Fig. 3C**). The HC mucin glycoforms identified by AgPAGE have previously been associated with increased sialylation^31^. These data together may indicate a distinct shift in MUC2 glycoform abundance due to loss of CFTR. Consistent with these protein data, *Muc2* transcript expression was also significantly increased in *Cftr*-deficient animals (**Fig. 3D**).

**Figure 3:**
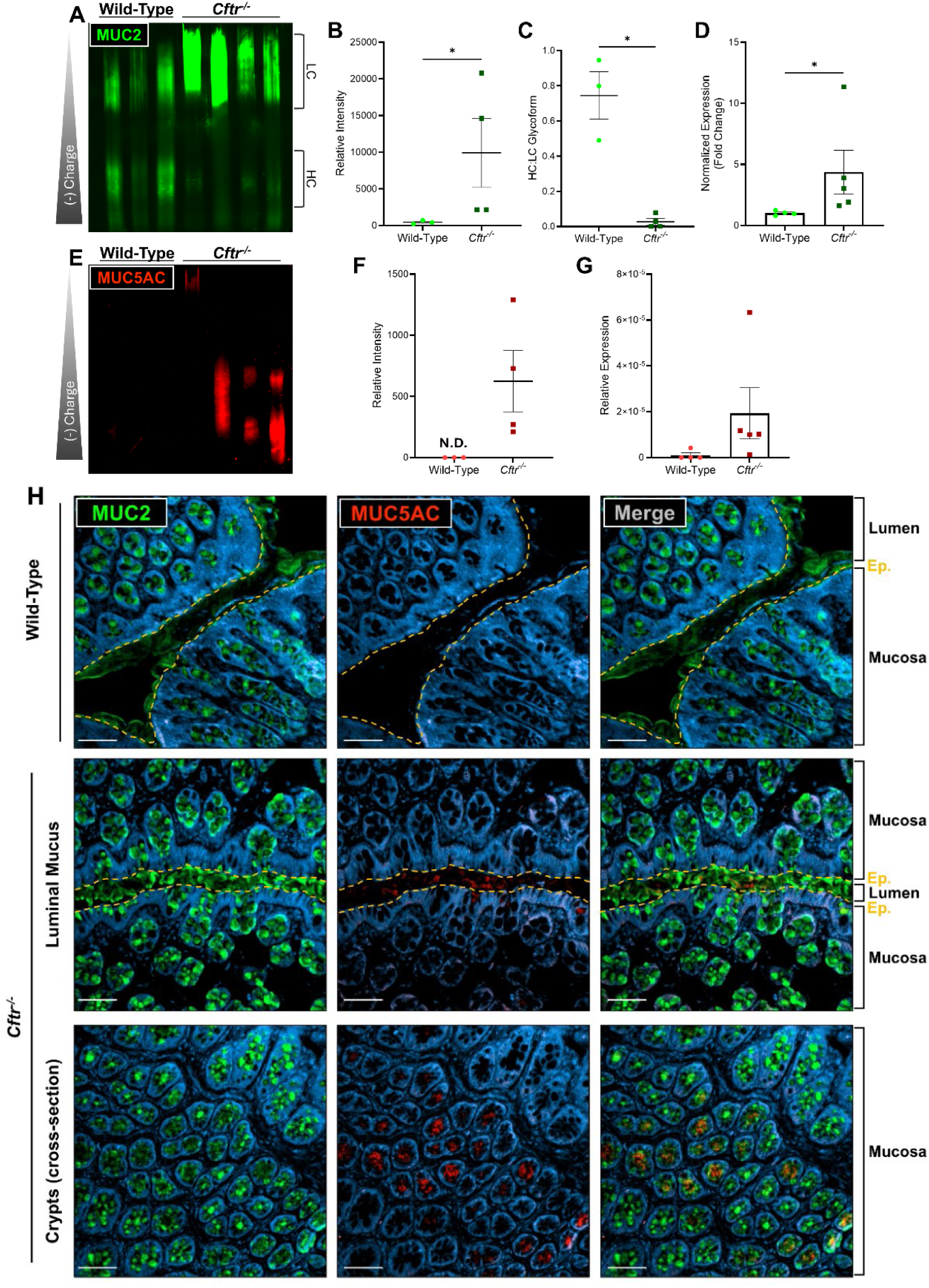
Increased MUC2 and MUC5AC comprises the Cftr^-/-^ colon mucosal system. (A) Native-charge gel electrophoresis immune-blotted for MUC2 (green). (B) Densitometry of MUC2 intensity of WT (N=3 rats) and Cftr^-/-^ (N=4 rats) mucus collected from rat colon. (C) High-charge glycoform intensity relative to low-charge glycoform. (D) RT-qPCR relative fold-change expression of Muc2 from colon tissue. (E) Native-charge gel electrophoresis immune-blotted for MUC5AC (red). (F) Densitometry of MUC5AC intensity of mucus collected from rat colon. (G) RT-qPCR relative fold-change expression of Muc5ac from colon tissue. (H) Immunofluorescence of MUC2 (Green) and MUC5AC (red) of WT and Cftr^-/-^ colon tissue highlighting both luminal space and goblet cells. (Scale bar in inset micrographs = 50 µm; magnification ×20). Data are presented as mean ± sem. Statistical significance was determined by Student’s t-test. *P < 0.05, **P < 0.01, **P < 0.001; NS, not significant. [**Ep.** = Epithelium]

Mucin-5AC (MUC5AC), was similarly increased in *Cftr*-deficient colons at both the protein (**Fig. 3E-F**) and transcript levels (**Fig. 3**), which has been observed in patients with UC, CRC, and pre-clinical models of colitis^42–44^. Immunofluorescence (IF) staining demonstrated co-localization of MUC2 and MUC5AC within the luminal mucus layer and mucin-producing goblet cells, whereas MUC5AC expression was absent in WT animals (**Fig. 3H**). Further examination revealed that MUC5AC expression was primarily localized to the base of the crypts and goblet cells positioned closer to the submucosa (**Supp. Fig. 3**). Collectively, these findings demonstrate substantial alterations in colonic mucin composition characterized by increased MUC2 and MUC5AC abundance and a shift in MUC2 glycoform distribution in *Cftr*-deficient animals.

### Reduced Colonic Mucin Sialylation in Cftr-Deficient Rats Despite Increased Mucin Abundance

To directly assess mucin sialylation, mucus from WT and *Cftr^-/-^* colons was evaluated using a pan-sialic acid Lectenz^®^ probe. Despite the increased abundance of gel-forming mucins in *Cftr*-deficient animals, a global reduction in mucin sialylation was observed in the *Cftr^-/-^* colon (**Fig. 4A**). Quantification by ELISA confirmed significantly reduced sialic acid levels in mucus collected from *Cftr*-deficient animals despite this increase (**Fig. 4B**). To further assess changes in mucin glycosylation, mucus was evaluated by ELISA with peanut agglutinin (PNA), a lectin that binds terminal Gal-β(1-3)-GalNAc structures and is commonly associated with desialylated O-glycans^45^. PNA staining was significantly increased in *Cftr^-/-^* colons (**Fig. 4C**), consistent with reduced mucin sialylation. Accordingly, an inverse relationship between PNA binding and sialic acid abundance was observed, with animals exhibiting lower sialic acid levels having increased PNA reactivity (**Supp. Fig. 4**). These data support a model of reduced sialylation in *Cftr*-deficient animals.

**Figure 4:**
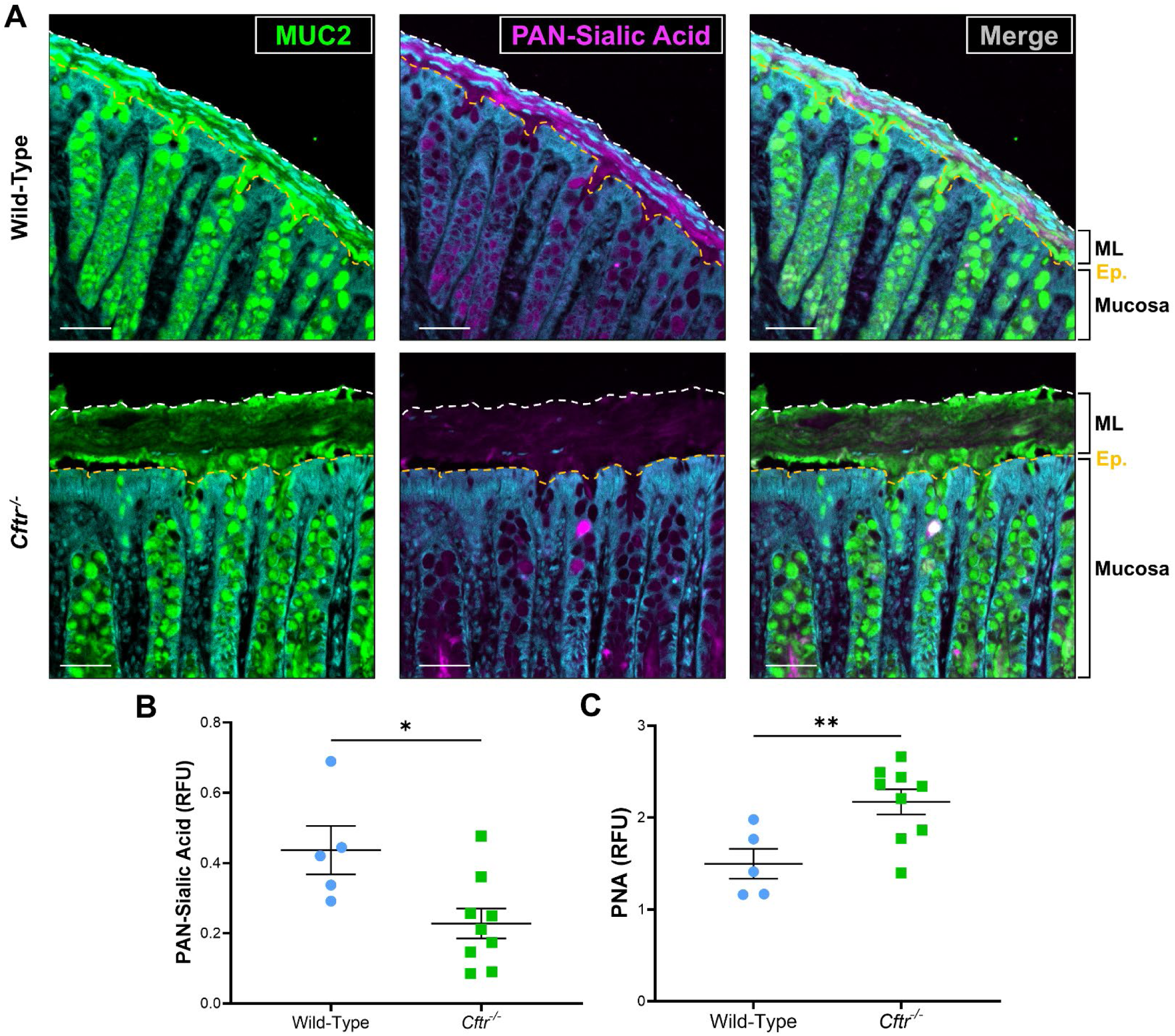
Loss of sialylation in the Cftr-deficient colon despite mucus accumulation. (A) Immunofluorescence of MUC2 (Green) and PAN-sialic acid lectenz (magenta) of WT and Cftr-/- colon tissue. (Scale bar in inset micrographs = 50 µm; magnification ×20). (B) PAN-sialic acid lectenz reactivity and (C) PNA lectin reactivity to mucus samples collected from WT and Cftr-/- rats via an indirect ELISA. Data are presented as mean ± sem. Statistical significance was determined by Student’s t-test. *P < 0.05, **P < 0.01, **P < 0.001; NS, not significant. [ML = Mucus Layer; Ep. = Epithelium]

### Hyposialylation driven by CFTR deficiency, impairs mucus barrier integrity

Because sialylation contributes to mucus barrier integrity and resistance to mucin degradation^35,36^, bacterial localization within the mucus layer was next evaluated using fluorescence in situ hybridization (FISH) with the pan-bacterial probe EUB-338. Representative images demonstrated increased bacterial encroachment toward the epithelium (**Fig. 5A-B**). Quantification of the distance between the epithelial surface and the nearest bacterial signal confirmed significantly greater bacterial encroachment in *Cftr*-deficient animals (**Fig. 5C**). IgA abundance was also increased in *Cftr^-/-^* colons, indicative of an elevated mucosal immune response (**Fig. 5D**). Collectively, these findings demonstrate that CFTR deficiency is associated with increased bacterial encroachment despite increased mucin abundance and upregulation of mucosal defense genes.

**Figure 5:**
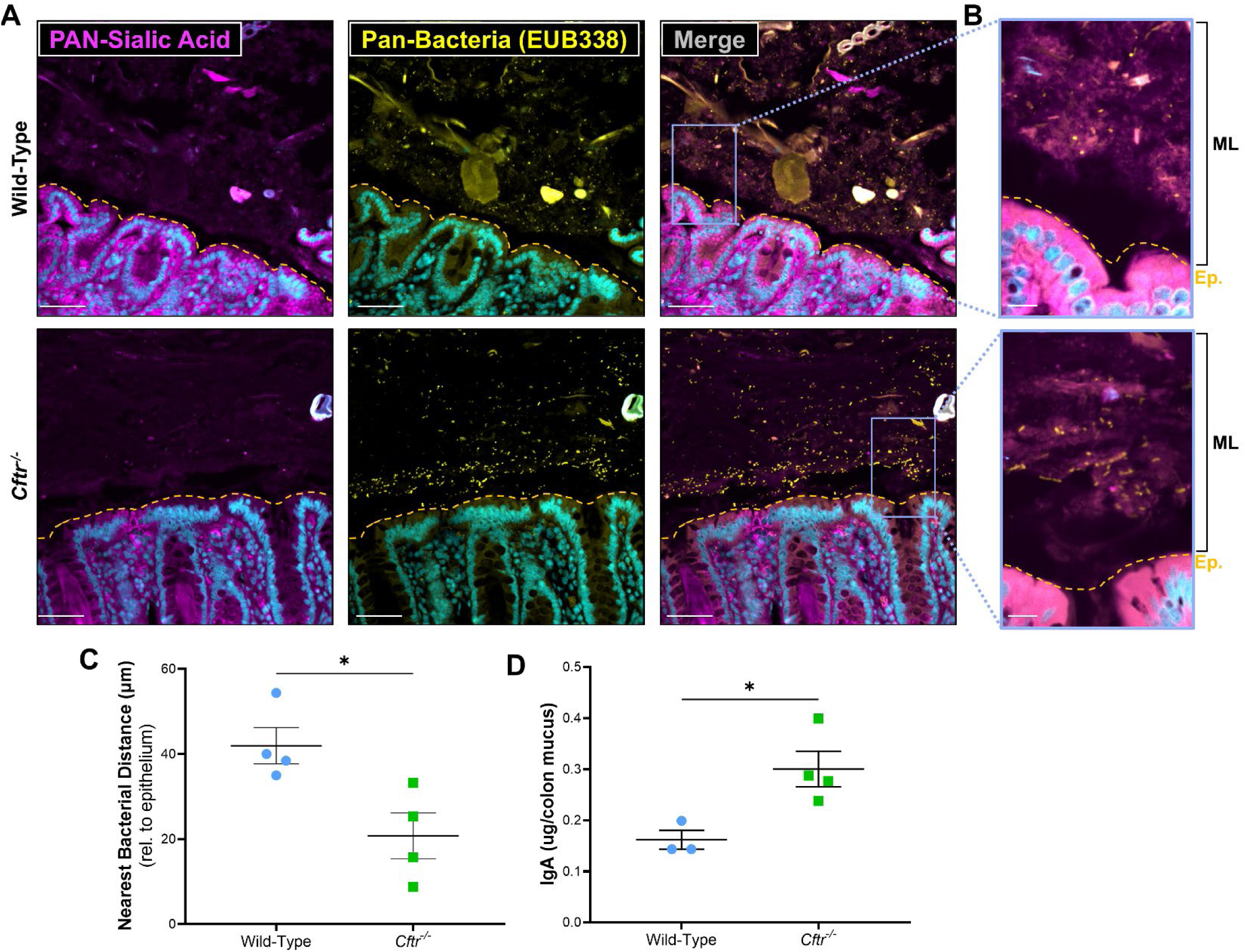
Reduced sialylation in colonic mucus elicits bacterial encroachment and elevated host IgA deposition. (A) Immunofluorescence of colon tissue collected from WT and CFTR^-/-^ rats using the PAN-sialic acid lectenz and EUB338 FISH probe. (Scale bar in inset micrographs = 50 µm; magnification ×20). (B) In-lay of magnified region highlighting bacterial encroachment (Scale bar in inset micrographs = 10 µm; magnification ×63. (C) Average nearest distance of EUB-338 stained bacteria to epithelium. (D) IgA levels in the mucus of WT and Cftr^-/-^ rats using sandwich ELISA. Data are presented as mean ± sem. Statistical significance was determined by Student’s t-test. *P < 0.05, **P < 0.01, **P < 0.001; NS, not significant. [**ML** = Mucus Layer; **Ep.** = Epithelium]

### CFTR Deficiency Is Associated with Microbial Dysbiosis and Increased Mucus-Degrading Capacity in the Colonic Mucus Layer

Given the increased bacterial encroachment within the mucus layer, we next evaluated the composition of mucus-resident bacteria in the colon. Full-length 16S rRNA sequencing was performed on mucus collected from the colon of both WT and *<u>Cftr</u>*-deficient rats (**Fig. 6A**), revealing distinct differences in microbial composition. These findings complement previous reports where fecal microbiome analysis showed dysbiosis in the CF rat model^46^. *Cftr*-deficient animals exhibited reduced alpha diversity (**Fig. 6B**), suggesting expansion of a less diverse microbial community. Consistent with this observation, Bray-Curtis dissimilarity analysis demonstrated a significant shift in β-diversity, indicating substantial alterations in the mucosal microbiome of *Cftr^-/-^* rats (**Fig. 6C**). To better define the functional consequences of reduced mucin sialylation and microbial dysbiosis, species-level taxonomic assignments were generated from full-length 16S sequencing, with 82% of reads assigned to amplicon sequence variants (ASVs) classified at the species level (**Supp. Table 3**). Relative abundance of species (>1%) further highlight compositional changes in *Cftr^-/-^* compared to WT (**Fig. 6D**). Predicted metagenomic analysis using PICRUSt2^47^ was then performed to infer microbial gene content and functional pathways. Because mucus degradation is mediated by microbial carbohydrate-processing enzymes, we focused on predicted enzyme commission (EC) classes associated with glycan metabolism. Within EC class 3 (hydrolases), enzymes belonging to subclass 3.2 (glycosidases) were the most enriched in *Cftr*-deficient animals (**Fig. 6E**), suggesting enhanced glycan-degrading potential.

**Figure 6:**
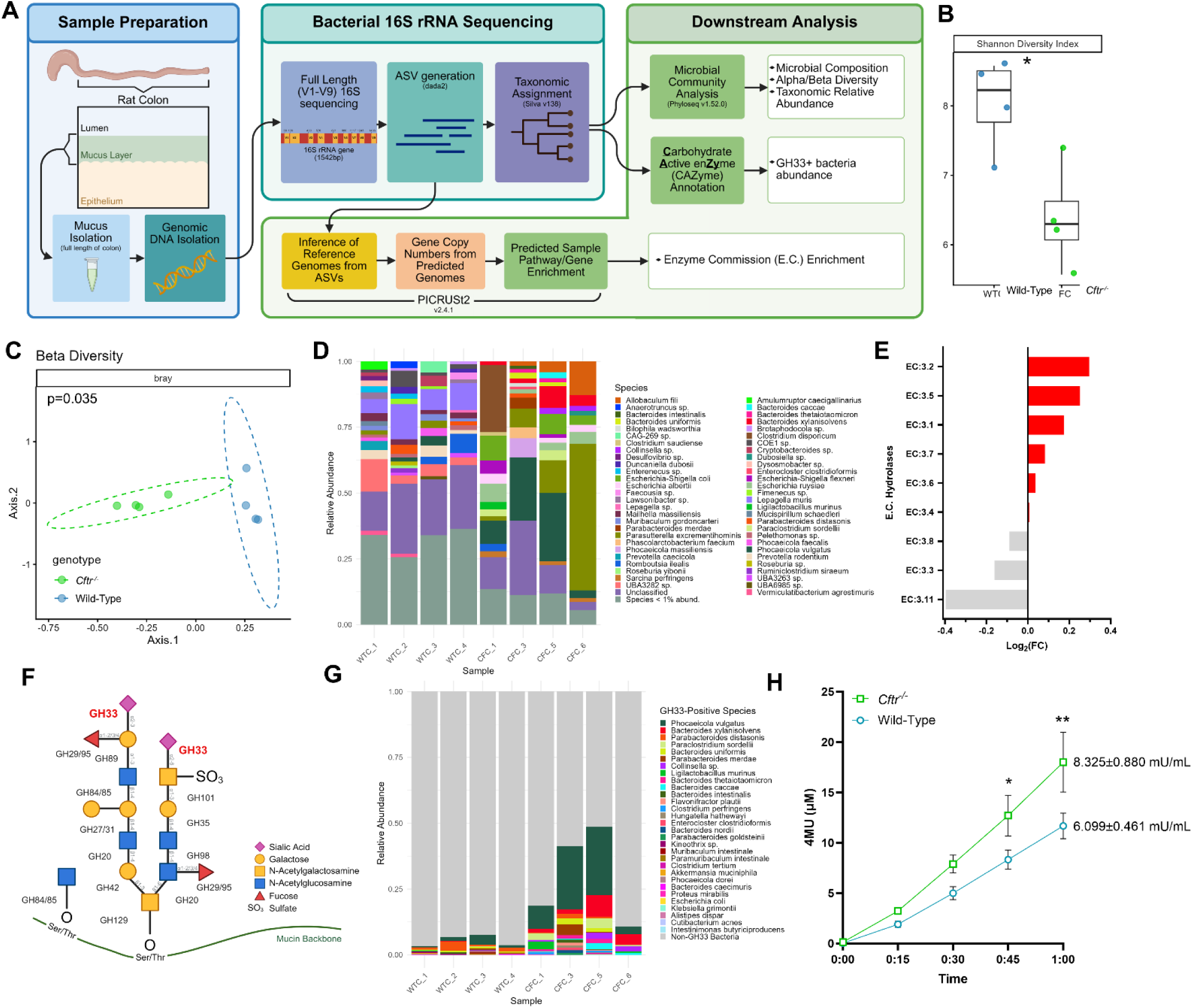
Altered mucus-residing microbiota in the Cftr^-/-^ colon have an increased mucin-degrading capacity. (A) Schematic for sample prep and sequencing of colon mucus from WT and Cftr^-/-^ rats. (B) Alpha diversity using the Shannon Index was calculated per animal (N=4 rats/genotype). Data are presented as mean ± sem. Statistical significance was determined by Student’s t-test. (C) Principal coordinate analysis using Bray-Curtis dissimilarity of 16S data to determine between-sample variation. Statistical significance was determined by PERMANOVA testing. (D) Relative abundance of species greater than 1% relative abundance in WT and Cftr^-/-^, highlighting a distinct shift in microbial composition. (E) Log2(FC) of E.C.3 (hydrolase) subclass expression of bacteria residing in Cftr^-/-^ colonic mucus compared to WT. (F) Representative schematic of CAZymes identified to cleave mucin glycans, highlighting GH33 in red. (G) Relative abundance of bacteria identified to have GH33, or sialidase, enzymes. (H) 4MU-neuraminic acid enzymatic acid measuring 4MU cleavage represented as average mU of activity per mL of colon mucus collected ± sem. Statistical significance was determined by two-way ANOVA with Tukey’s multiple comparisons test. Statistical significance was determined by Student’s t-test. *P < 0.05, **P < 0.01, **P < 0.001; NS, not significant.

To further evaluate mucus-degrading capacity, predicted enzyme profiles were analyzed using the <u>C</u>arbohydrate-<u>A</u>ctive en<u>Z</u>ymes (CAZy) database, which classifies enzymes involved in carbohydrate metabolism^37,48,49^(**Fig. 6F**). Analysis of CAZyme families identified an increased abundance of bacteria harboring GH33 enzymes, a family that shows capability of removing terminal sialic acid residues from mucin glycans (**Fig. 6G**). Consistent with these predictions, direct measurement of enzymatic, sialidase activity using a 4MU-NANA assay demonstrated significantly increased sialidase activity in colon mucus from *Cftr*-deficient animals (**Fig. 6H**). Together, these findings suggest that reduced sialylation in the *Cftr*-deficient colon may arise from host-associated alterations in glycosylation pathways and increased microbial sialidase activity, further impairing gut barrier integrity.

## Discussion

The present study suggests that CFTR may regulate host-microbial interactions by governing the colonic mucus glycome and, consequently, altering mucosal homeostasis. We show that *Cftr*-deficiency results in dysbiosis of mucus-resident bacteria characterized by reduced α-diversity, β-diversity, and enrichment of mucin glycan degradation. These alterations coincided with reduced mucin sialylation, upregulated mucin levels, and microbial encroachment toward the colonic epithelium. In parallel, *Cftr*-deficient animals exhibited transcriptional signatures indicative of altered mucosal defense and inflammatory responses. Collectively, our findings support a mechanistic framework whereby CFTR loss reshapes the functional capacity of the mucus-resident microbiota, promoting desialylation of mucins and impairing barrier function. This work expands our current understanding of CF GI disease by identifying sialylation as the interface for microbiome-mediated remodeling of the mucosal glycome and CF intestinal pathology.

Chronic systemic and intestinal inflammation has been described in all ages of pwCF^12,50,51^ and during the early development of both CF mice^52,53^ and rat^54^ models. We therefore evaluated the inflammatory profile of the large intestine after the emergence of the rat’s inflammatory and obstructive lung phenotype^55^ to examine alterations of mucosal glycosylation within the sustained inflammatory state associated with *Cftr*-deficiency and their relevance to GI comorbidities in pwCF. From the transcriptional evaluation of colonic tissue, there was a significant enrichment of inflammatory and immune-associated pathways, indicating broad activation of intestinal immune responses (**Fig. 2D; Supp. Fig. 1**). Of the top differentially expressed genes, *Cxcl9* and *Cxcl10* were upregulated, which is particularly noteworthy given their established roles in immune-cell trafficking during intestinal inflammation and implication in CRC^56–59^. Combined with elevated *Tnf* and *Il1a*, these data indicate a pro-inflammatory colonic environment that may contribute to the immune activation and tissue pathology observed in *Cftr*-deficient animals^60^. Moreover, histological evidence of immune cell infiltration (**Fig. 1**) and increased splenic weight (**Supp. Fig. 5**), support both local and systemic immune activation in this model brought on by the deficiency in CFTR, consistent with what is found in pwCF^51^. Collectively, these findings support that the loss of CFTR is associated with a chronic inflammatory state in the colon.

Histopathological evaluation further demonstrated increased mucus accumulation, goblet cell hyperplasia/hypertrophy, and epithelial architectural abnormalities in *Cftr^-/-^* rats compared to WT (**Fig. 1**). Goblet cell expansion and increased mucin production likely represent an adaptive host response to chronic epithelial and mucosal stress aimed at preserving barrier integrity. Chronic mucus hypersecretion imposes substantial demands on the endoplasmic reticulum (ER), and persistent ER stress has been linked to goblet cell dysfunction, altered mucin glycosylation, barrier impairment, and intestinal inflammation^23,33,61,62^. Consistent with increased secretory demands, RNA-sequencing revealed enrichment of pathways associated with *ER unfolded protein response, response to ER stress, regulation of Golgi organization, regulation of post-translational protein modification, and protein secretion* (**Fig. 2D; Supp. Table 4**). In CF, defective ion transport and mucus stasis may further exacerbate these secretory stress responses, while loss of CFTR-mediated ion transport may alter the pH of the secretory pathway, potentially affecting mucin processing and glycosylation^24,63,64^. Consistent with this hypothesis, we observed broad transcriptional downregulation of sialyltransferases, suggesting a diminished host capacity to maintain normal mucin sialylation (**Supp. Fig. 2**). Together with increased expression of mucosal defense and barrier-associated genes (*Fcgbp*, *Tff3*, *Retnlb*, *Reg3g*, *Clca1*, *Lypd8*, and *Muc13*), these findings suggest activation of a broad compensatory mucosal defense program aimed at preserving barrier integrity. However, sustained secretory demand coupled with CFTR-dependent defects in epithelial secretion may contribute to the production and release of incompletely processed or aberrantly glycosylated mucins or other mucus-associated proteins.

In this pro-mucin response, expression of MUC2, the major gel-forming intestinal mucin, was increased in the colon (**Fig. 3**), suggesting enhanced mucus production associated with goblet cell expansion and mucosal defense^23^. Although mucus accumulation is commonly upregulated during initial inflammatory insults to the colon, progression to chronic disease is often accompanied by mucus barrier failure, bacterial penetration, and epithelial dysplasia^34,42,44,65,66^. In our study, epithelial alterations (as defined in **Supp. Table 1**) were characterized by hyperplasia/dysplasia and serrated lesions (**Fig. 1**). These findings are consistent with early mucosal injury and suggest that this model may capture an initial stage of colitis before the onset of more severe pathology, like CRC. Interestingly, native-charge AgPAGE analysis revealed upregulation of specifically the lower-charge MUC2 glycoform, suggesting altered mucin glycoform distribution and a potentially pathologic state (**Fig. 3A**). Similar low-charge glycoforms have been described for the predominant airway mucin, MUC5B, and are associated with CF and other chronic muco-obstructive airway diseases^31,67–70^. Our previous work demonstrated that loss of sialic acid promotes formation of these lower-charge mucin species^31^. To our knowledge, this is the first report describing a charge-shifted, potentially pathologic MUC2 glycoform in the intestine. Consistent with this observation, lectin-based analyses demonstrated reduced mucin sialylation despite increased mucin abundance (**Fig. 4**). Given the contributions of terminal sialic acids to mucin expansion, barrier integrity, and host–microbe interactions, we speculate that reduced MUC2 sialylation may alter its biophysical properties, including compaction, viscosity, and density, although these effects require direct investigation. Reduced mucin sialylation has also been associated with pro-inflammatory GI environments and impaired epithelial barrier function in other chronic GI diseases^35,36^. Notably, whereas many chronic GI diseases are characterized by reduction of the mucus layer, our findings suggest that CFTR deficiency is associated with increased MUC2 abundance (**Fig. 3A-B**) alongside reduced sialylation (**Fig. 4B**), identifying a distinct mucin phenotype that may contribute to intestinal dysfunction in CF.

We also observed increases in MUC5AC in *Cftr*-deficient rats, which was not expressed in the WT cohort (**Fig. 3**). This finding is consistent with previous reports suggesting MUC5AC is a pro-inflammatory-associated gel-forming mucin not normally expressed in the healthy colon^42,43,66^. MUC5AC has been implicated in the maintenance of barrier integrity and protection against bacterial infiltration and is similarly increased in UC, CRC, and other chronic inflammatory conditions of the GI tract^42,65^. Induction of MUC5AC may represent an adaptive mechanism aimed to limit microbial exposure and preserve epithelial integrity in the setting of chronic inflammation and bacterial encroachment. Interestingly, we found that in addition to being secreted to the colon lumen, MUC5AC production localizes to the crypt base and a subset of basal goblet cells adjacent to the submucosa and stem-like niche (**Supp. Fig. 3**). This may reflect activation of a protective epithelial response in regions critical for tissue maintenance and regeneration. We posit that while increased MUC5AC may initially serve a protective role within the CF colon, its sustained expression, as a consequence of *Cftr*-deficiency, may alter the crypts and the surrounding stem-cell microenvironment through epithelial remodeling^8,71^. This phenomenon may predispose the epithelium to neoplastic transformation and potentially explain the elevated CRC risk observed in pwCF^8,11,13^. Consistent with this hypothesis, aberrant colonic MUC5AC expression occurs in precancerous polyps and serrated lesions^43,72,73^. Further studies are needed to determine whether sustained MUC5AC expression contributes to neoplastic changes in the setting of CFTR deficiency and whether its distinct localization within the colonic epithelium serves region-specific functions in maintaining barrier integrity.

With the altered mucus composition, *Cftr^-/-^* rats also exhibited increased bacterial encroachment to the epithelium, indicating compromised barrier function (**Fig. 5B-D**). We speculate that altered mucin glycosylation following CFTR loss may contribute to this phenotype by changing the availability of host-derived glycans and promoting microbial expansion within the mucus layer. Importantly, the contribution of the microbiota to reduced mucin sialylation cannot be overlooked. Microbiome analysis of isolated colonic mucus revealed enrichment of GH33 CAZymes, suggesting an increased capacity for microbial utilization of host-derived sialylated glycans (**Fig. 6G**). Consistent with this prediction, *Cftr*-deficient colonic mucus exhibited significantly increased sialidase activity compared to WT littermates (**Fig. 6H**). However, because this assay measures global sialidase activity, the relative contributions of host- versus microbiota-derived enzymes to mucin desialylation remain undetermined. Collectively, these findings suggest that CFTR deficiency promotes a host-microbial environment characterized by increased microbial glycan-degrading capacity and sialidase activity, potentially contributing to progressive remodeling of the mucus glycome and impaired barrier function. Previous studies have established the expansion of mucin-degrading bacteria in IBD and UC contributes to bacterial encroachment and penetration, exacerbating mucosal inflammation^37,39,49^. The increased abundance of mucin-degrading bacteria, together with reduced mucin sialylation and elevated sialidase activity, supports a model in which microbial remodeling of the mucosal glycome contributes to mucus barrier dysfunction and perpetuation of intestinal inflammation in *Cftr*-deficient rats.

These observations raise the possibility that CFTR-dependent alterations in mucus secretion and glycosylation contribute to microbial dysbiosis by creating a favorable environment for mucin-degrading bacteria. These findings are consistent with previous reports demonstrating microbial dysbiosis in *Cftr*-deficient animals and pwCF^46,74^. Longitudinal studies evaluating the effects of HEMT on the intestinal microbiome in pwCF have reported variable outcomes, with some demonstrating shifts toward a more diverse microbial composition^75,76^ and others reporting minimal or unsustained changes^77–79^. Given the established benefits of HEMT in improving pulmonary outcomes and reducing local and systemic inflammation in patients with CF^51^, its effects on GI manifestations represent an increasingly important area of investigation. Specifically, is mucin-sialylation a target for CFTR mutation-agnostic therapy in GI disease in pwCF? In recurrent UC, with a similar pathology of an impaired mucosal glycome, dysbiosis, and mucus barrier integrity, a recent clinical trial has found preliminary success in the efforts to recover colon mucus sialylation utilizing a sialidase inhibitor, oseltimivir, and finding it to have a protective effect on the host^80^. Similar treatment targeting the same host-microbial mechanism as this study may have success in pwCF. Collectively, this work provides a foundational characterization of the effects of CFTR loss on colonic mucus biology and identifies altered mucin sialylation, host inflammatory responses, and microbial dysbiosis as interconnected features of intestinal disease in CF. By linking CFTR-dependent epithelial dysfunction with microbiome-driven remodeling of mucus glycans, these findings provide new mechanistic insight into the GI comorbidities in CF and highlight host-microbial interactions within the mucus layer as a potential therapeutic target beyond correction of the underlying ion transport defect.

### Limitations

#### Laxative Use

While osmotic laxatives have been shown to change microbial composition and alter intestinal metabolism in rats^81^, osmotic laxatives are supplemented into the water (50% GOLYTELY) of all *Cftr^-/-^* and WT rats. Without laxatives, there is increase in mortality in the *Cftr*^-/-^ rats due to gastrointestinal obstruction. It should also be noted that chronic laxative use is very common for pwCF, even when on HEMT^14,15^.

## Methods

### Sex as a biological variable

Male and Female rats were used in all experimental groups, and similar findings are reported for both sexes.

### Animal Harvest

All animal experiments used WT or *Cftr^-/-^* Sprague–Dawley rats^54,55^. Weaned rats were maintained on a standard rodent diet. Animals were euthanized by isoflurane followed by cutting of the diaphragm and exsanguination of the apex of the heart. Animals used in this study were ≥ 6 months or post-development of CF lung phenotype^55^. <u>Mucus Collection:</u> Following excision, colons were opened longitudinally and 1 mL PBS containing 1x cOmplete protease inhibitor cocktail (unless otherwise indicated) was added apically. The mucus layer was gently collected using a cell scraper and transferred to 1 mL PBS. Remaining colon tissue was snap-frozen for downstream analyses. Mucus samples were rotated overnight at 4°C and centrifuged at 300 × g for 30 min to remove insoluble debris. The supernatant, representing the soluble mucus fraction, was collected for mucin analyses and quantified using a modified Bradford assay as previously described^82^. The insoluble pellet was resuspended in 6 M urea to solubilize MUC2 and rotated overnight at 4°C. Samples were centrifuged at 300 × g for 30 min, and the resulting supernatant was collected and quantified for subsequent analyses.

#### Tissue Collection/Fixation

Colons were excised, arranged in a Swiss-roll configuration, and fixed in Methacarn solution as previously described to preserve mucus layer architecture^83^. Fixed tissues were paraffin-embedded and sectioned at 5 μm. Colonic tissues designated for molecular analyses were snap-frozen immediately after collection.

### Transcriptomics

#### RNA Preparation

Total RNA was isolated from approximately 60 mg of snap-frozen colon tissue homogenized in 1 mL TRIzol Reagent (Invitrogen; Cat#15596026) according to the manufacturer’s instructions. Following chloroform-mediated phase separation, the aqueous phase was collected for RNA extraction and quantified. For each sample, 0.5 μg RNA was treated with DNase I (IBI Scientific; Cat#IB47450) and purified using GeneJET RNA Cleanup and Concentration Micro Kit spin columns (ThermoFisher Fisher Scientific; Cat#K0732). Purified RNA (60-80 ng/μL) was submitted to Plasmidsaurus for sequencing.

#### RNA Sequencing

RNA was sequenced on an Illumina NovaSeq X Plus platform (catalog no. 20084804) and quality-control, filtering, and alignment were done by Plasmidsaurus. In summary, quality of the fastq files was assessed using FastQC v0.12.1. Reads were then quality filtered using fastp v0.24.0 with poly-X tail trimming, 3’ quality-based tail trimming, a minimum Phred quality score of 15, and a minimum length requirement of 50 bp. Quality-filtered reads were aligned to the reference genome using STAR aligner v2.7.11 with non-canonical splice junction removal and output of unmapped reads, followed by coordinate sorting using samtools v1.22.1. PCR and optical duplicates were removed using UMI-based deduplication with UMIcollapse v1.1.0. Alignment quality metrics, strand specificity, and read distribution across genomic features were assessed using RSeQC v5.0.4 and Qualimap v2.3, with results aggregated into a comprehensive quality control report using MultiQC v1.32. Gene-level expression quantification was performed using featureCounts (subread package v2.1.1) with strand-specific counting, multi-mapping read fractional assignment, exons and three prime UTR as the feature identifiers, and grouped by gene_id. Final gene counts were annotated with gene biotype and other metadata extracted from the reference GTF file.

#### Differential Expression Analysis

Differential expression analysis was performed in R (v4.5.0) using DESeq2 (v1.48.2). Gene expression differences between *Cftr^-/-^* and WT animals were assessed using the Wald test with Holm-Bonferroni correction for multiple comparisons. Principal component analysis (PCA) was performed on normalized count data and visualized using ggplot2^84^ (v4.0.3). Differentially expressed genes were defined by an adjusted *P* value < 0.05 and an absolute log2 fold-change > 1. Heatmaps and volcano plots of significantly differentially expressed genes were generated using GraphPad Prism (v11.0.0).

#### Functional Enrichment

Gene set enrichment analysis (GSEA) was performed using clusterProfiler (v4.16.0) with Gene Ontology Biological Process (GO BP) and Human Phenotype Ontology (HPO) gene sets obtained from msigdbr (v26.1.0). Enriched pathways were identified using Holm-Bonferroni-adjusted *P* values < 0.05. Network and enrichment plots of GSEA were generated using Enrichplot^85^ (v1.28.4). Gene set variation analysis (GSVA; v2.2.1) was used to calculate sample-level pathway activity scores. GSVA scores were plotted alongside their log2 fold-change and corresponding p-value for the respective pathways using GraphPad Prism (v11.0.0).

### Agarose-polyacrylamide Gel Electrophoresis (AgPAGE) Mucin Blotting

Mucus samples from *Cftr^-/-^* and WT rats were reduced in 10 mM dithiothreitol (DTT) in 6 M urea for 5 h at 37°C and alkylated with 25 mM iodoacetamide overnight. Mucins were separated by AgPAGE as previously described^82^. Samples (50 μg) were resolved on a 1% agarose, 1.5% polyacrylamide gel containing 4 M urea at 80 V for 3.5 h and transferred to a 0.45-μm nitrocellulose membrane at 40 V for 6 h. Membranes were probed with anti-MUC2 antibody (GeneTex; Cat#GTX100664; 1:1000) followed by IRDye® 800RD goat anti-rabbit IgG (LI-COR; Cat#926-32211; 1:10,000), or with anti-MUC5AC (45M1; Santa Cruz Biotechnology; Cat#SC-21701) followed by IRDye® 680RD goat anti-mouse IgG (LI-COR; Cat#926-68070; 1:10,000). Fluorescent signals were detected using an Odyssey® CLx Infrared Imaging System (LI-COR Biosciences). Band intensities were quantified by densitometric analysis using ImageJ (v1.54p) and Fiji.

### Quantitative Reverse Transcription Polymerase Chain Reaction (RT-qPCR)

Total RNA was extracted using the Mini Total RNA Kit (IBI Scientific, cat. IB47302) from snap-frozen rat colon as described by the manufacturer’s protocol. cDNA was synthesized using a Maxima H Minus cDNA Synthesis Master Mix with the dsDNase kit (ThermoFisher; cat. EP0751). Real-time quantitative PCR was performed on Applied Biosystems StepOnePlus with the following TaqMan probes: MUC2 Rn01498206, MUC5AC Rn01451252, GAPDH Rn01775763 (ThermoFisher).

### Histological and Fluorescence Imaging and Analysis

#### Tissue Staining

Paraffin-embedded colonic sections were stained with hematoxylin and eosin (H&E) or Alcian Blue-periodic acid-Schiff (AB-PAS) by the UAB Comparative Pathology Laboratory (CPL) core for histological evaluation. Brightfield images were acquired using a Nikon microscope.

#### Histomorphological evaluation

H&E-stained sections were imaged in three representative fields per animal at 10× magnification. Histopathological scoring was performed by a blinded investigator as previously described^41^. Scores from the three fields were averaged to generate a single value for each animal. AB-PAS-stained sections were used to quantify goblet cell number and size. Three representative fields per animal were analyzed, and measurements were averaged for statistical analyses.

#### Immunofluorescence

Tissue sections were rehydrated and blocked with 5% bovine serum albumin (BSA) in PBS containing 0.1% Tween-20 (PBS-T). Sections were incubated overnight with MUC5AC (45M1)-594 (1:20; Santa Cruz Biotechnology; Cat#SC-21701), followed by incubation with anti-MUC2 antibody (1:200) for 1 h at room temperature and detection with Alexa Fluor 488-conjugated anti-rabbit secondary antibody. Slides were dehydrated and mounted with VECTASHIELD Antifade Mounting Medium containing DAPI (Vector Laboratories; Cat#H-1200-10).

#### Fluorescence in-situ hybridization (FISH) staining

Tissue sections were rehydrated and UV-C crosslinked in PBS for 20 min. Sections were hybridized overnight at 50°C with 20 ng/μL EUB338 probe in hybridization buffer (0.9 M NaCl, 20 mM Tris-HCl, 0.1% SDS, and 8 M urea). Following hybridization, slides were washed in 0.9 M NaCl and 20 mM Tris-HCl at 50°C for 30 min, rinsed with PBS, and blocked with 5% BSA in binding buffer (10 mM EPPS, 100 mM NaCl, pH 7.4) containing 0.1% Tween-20. Sections were then incubated with pan-Lectenz-SureLight (Lectenz Bio; Cat#SK0501F) for 2 h at room temperature. Slides were dehydrated and mounted with VECTASHIELD Antifade Mounting Medium containing DAPI (Vector Laboratories; Cat#H-1200-10).

#### Imaging and analysis

Fluorescence images were acquired using a ZEISS Axio Observer microscope equipped with a Hamamatsu ORCA-Flash4.0 LT monochrome camera and ZEN Blue software. Images were captured at 20× and 63×magnification using fixed exposure, gain, and threshold settings for each fluorescence channel. Images were processed and analyzed using ImageJ (v1.54p) and Fiji. <u>Bacterial localization relative to the</u> <u>epithelium</u> was determined using a distance map generated from the DAPI channel to define the epithelial boundary. Bacterial signals identified in the FISH channel were overlaid onto the distance map, and the distance of each bacterial signal from the epithelial surface was calculated. Distance-frequency histograms were generated for each image, and the position of the peak closest to the epithelial surface was used to represent the nearest bacterial population. Measurements from three representative images were averaged to generate a single value for each animal.

### Enzyme-linked Immunosorp Assay (ELISA)

#### Indirect PAN-lectenz ELISA

Immulon 2 HB (ThermoFisher; cat. 3455) 96-well plates were coated with mucus collected from WT and CF rat colon, diluted to 10 ng/mL incubated overnight at 4 °C in binding buffer (10mM EPPS, 100mM NaCl; pH 7.4). Plates were blocked with 5% BSA in binding buffer, then incubated with Pan Lectenz (80 μg/mL) (Lectenz Bio; cat. SP0502B) for 2 h at RT, followed by extensive washing with binding buffer containing 0.1% Tween-20. Next, incubation with 1X streptavidin-conjugated HRP (ThermoFisher; cat. ESTREPT) for 1.5 h. Plates were developed with TMB substrate (ThermoFisher; cat. PI34021) and reactions were stopped by the addition of 0.5 M H_2_SO_4_. Measurement of absorbance at OD450nm was conducted on Synergy Mx microplate reader (BioTek Instruments).

#### Indirect PNA Lectin ELISA

Immulon 2 HB (ThermoFisher; cat. 3455) 96-well plates were coated with mucus collected from WT and CF rat colon, diluted to 1 ng/mL incubated overnight at 4°C in PBS. Plates were blocked with 5% BSA in PBS-T, pH 7.4 and incubated with PNA (20 μg/mL) (Vector Labs; cat. B-1075) for 2 h at RT, followed by extensive washing with PBS-T. Next, incubation with 1X streptavidin-conjugated HRP (ThermoFisher; cat. ESTREPT) for 1.5 h. Plates were developed with TMB substrate (ThermoFisher; cat. PI34021) and reactions were stopped by the addition of 0.5 M H_2_SO_4_. Measurement of absorbance at OD450nm was conducted on Synergy Mx microplate reader (BioTek Instruments).

#### Sandwich IgA ELISA

MaxiSorp 96-well plates (ThermoFisher; cat. 12-565-135) were coated overnight at 4°C with Ig (10 μg/ml; SouthernBiotech; cat. 1010-01) and blocked with 1% BSA in PBS for 1 h. Mucus collected from WT and CF rat colon extracts were incubated for 1h, followed by detection with HRP-conjugated antibody specific for IgA (SouthernBiotech; cat. 1040-05). Plates were developed with TMB substrate (ThermoFisher; cat. PI34021). Measurement of absorbance at OD450nm was conducted on Synergy HTX microplate reader (BioTek Instruments), with wavelength correction at OD540nm.

### Microbiomics

#### Mucus Preparation

PBS (without protease inhibitors) was applied apically to the full length of colon (∼5in). Mucus wash was collected and subjected to DNA isolation via the Wizard^®^ Genomic DNA Purification Kit (Promega; cat. A1120) per manufacturer’s protocol. Monarch^®^ Spin gDNA Extraction Kit (New England Biolabs; cat. T3010) clean-up, per manufacturer’s protocol, was conducted on samples that did not reach purity.

#### Full-length 16S sequencing

Samples (15 ng/μL) were submitted to SeqCenter in Pittsburg, PA. In summary, analyses followed the PacBio HiFi-16S-Workflow^86^. Sequences were imported to Qiime2^87^ for analysis. Primer sequences were removed using Qiime2’s cutadapt3 plugin using the following degenerate primer queries: Forward Trim Sequence 27f AGRGTTYGATYMTGGCTCAG, Reverse Trim Sequence 1492r RGYTACCTTGTTACGACTT. Sequences were then denoised using Qiime2’s dada2 plugin^88^. Denoised sequences were placed into a feature table detailing which amplicon sequence variants (ASVs) were observed in which samples, and how many times each ASV was observed in each sample. Identified ASVs were taxonomically assessed using the Silva 138 99% full-length sequence database^89^ and the VSEARCH5^90^ utility within Qiime2’s feature-classifier plugin. ASVs were then collapsed to their lowest taxonomic units (strain, species, genus, etc.), and their counts were converted to reflect their relative frequency within a sample.

#### Microbiomic Analysis

ASV tables, operational taxonomic unit (OTU) tables, and phylogenetic trees were imported into phyloseq (v1.52.0) in R (v4.5.0) for downstream analyses. Alpha diversity metrics were calculated and compared between genotypes using unpaired two-tailed Student’s t tests. Bray-Curtis dissimilarities were calculated and visualized by principal coordinates analysis (PCoA), with group differences assessed using permutational multivariate analysis of variance (PERMANOVA) implemented in vegan (v2.7-2). Taxonomic composition at the phylum level was visualized using relative abundance plots. Predicted functional profiling was performed using PICRUSt2 (v2.4.1) to infer Enzyme Commission (E.C.) abundances from 16S rRNA gene sequencing data. Differential enrichment of glycoside hydrolase-associated E.C. 3.2 enzyme families was calculated as fold change between genotypes and visualized in GraphPad Prism (v11.0.0). Bacterial genomes were annotated for glycoside hydrolase family 33 (GH33) enzymes using the Carbohydrate Active Enzyme (CAZy) database^48^, and taxa harboring GH33 enzymes were visualized using relative abundance plots.

### Sialidase Activity 4MU Assay

Sialidase activity in colonic mucus was quantified using the fluorogenic substrate 4-methylumbelliferyl N-acetylneuraminic acid (4MU-NANA; MedChemExpress; Cat#HY-W019823/35MG). Immediately after tissue harvest, mucus was collected in an equal volume of PBS without protease inhibitors, rotated at 4°C for ≥2 h, and centrifuged at 300 × g for 30 min to remove insoluble debris. The resulting supernatant was used for enzymatic analysis. Samples were diluted two-fold in enzyme buffer (50 mM sodium acetate, 20 mM NaCl, 4 mM CaCl₂, pH 6.0) and plated in duplicate (100 μL/well) in black, flat-bottom 96-well plates (Greiner; Cat#655086). 4MU-NANA was added to a final concentration of 250 nM, and fluorescence was measured immediately at 15-min intervals for 60 min at 37°C using a Synergy Mx microplate reader (BioTek Instruments) with excitation/emission wavelengths of 360/450 nm. Wells containing enzyme buffer and substrate alone were used for background correction. A 4-methylumbelliferone (4MU; Cayman Chemicals; cat. 29603) standard curve ranging from 0.007 to 250 μM was generated for each experiment. Background-corrected fluorescence values were converted to 4-MU concentrations and used to calculate substrate turnover. Reaction linearity was assessed by Pearson linear regression analysis of the time-course data, and sialidase activity was reported as mU/mL of colonic mucus.

### Statistics

Statistical analyses were performed using GraphPad Prism (v11.0.0) or in R (v4.5.0). Comparisons between genotypes were analyzed using unpaired two-tailed Student’s t tests. Statistical methods for transcriptomic and microbiome analyses are described in their respective sections. Data are presented as mean ± SEM, and statistical significance was defined as P < 0.05. Significance is denoted as follows: P < 0.05 (*), P < 0.01 (**), and P < 0.001 (***).

### Study approval

All animal experiments at UAB were conducted in accordance with the University of Alabama at Birmingham (UAB) Institutional Animal Care and Use Committee (IACUC) approved protocols. Animals were bred and housed in standard cages with a 12-h light/dark cycle with ad libitum access to food and water with laxatives and were routinely monitored. Rats of the same sex were co-housed from time of weaning to study conclusion.

### Data availability

Supplemental files, RNA-seq, and 16S rRNA gene sequencing data may be available upon request.

## Manuscript information

### Author contributions

HJM, SK, SB, CLM, and JWB conceived and designed the study and contributed to data analysis and interpretation. HJM, CFA, KLA, LIJ, MR, and MW contributed to data acquisition and analysis. KLA and MR assisted with animal harvests and tissue collection. HJM and JWB prepared figures and drafted and revised the manuscript. All authors reviewed and approved the final manuscript. Author order reflects overall contributions to the study.

### AI disclosure

Microsoft 365 Copilot (GPT-5-based model) was used between August 2026 and November 2026 to assist with language editing, text refinement, and drafting of manuscript sections. All scientific content, data analysis, interpretation, and final approval were performed by the authors. The authors assume full responsibility for ensuring the integrity and accuracy of AI output presented in this article.

## Acknowledgments

We acknowledge the University of Alabama at Birmingham (UAB) Comparative Pathology Laboratory for tissue embedding, sectioning, and H&E and AB-PAS staining services. We additionally thank the UAB Cystic Fibrosis Research Center for providing resources, infrastructure, and scientific support that contributed to this study.

