## Supplemental File for "Loss of CFTR disrupts host-microbial regulation of colonic mucin sialylation and mucus barrier function"

### Supplemental Materials

**Supplemental Table 1:** Description of histopathological scoring criteria per tissue section

| | Nomenclature | Histomorphological characteristics | Points in Score |
|---|---|---|---|
| Immune Cell Infiltrate | Mucosa | Normal | **0** |
| | | Mild | **1** |
| | | Modest | **2** |
| | Submucosa | Severe | **3** |
| | | Normal | **0** |
| | | Mild to Modest | **1** |
| | | Severe | **2** |
| | Muscularis | Normal | **0** |
| | | Moderate to Severe | **1** |
| Epithelial damage | Intraepithelial lymphocytes | Lymphocytes (small round cells without discernible cytoplasm) located between epithelial cells of the intestinal mucosa. | **1** |
| | Crypt abscesses | Masses of neutrophile granulocytes (immune cells with typically segmented nuclei) accumulating in a crypt lumen. | **2** |
| | Erosion | Loss of the epithelium, intact basement membrane. | **2** |
| | | Fibrin depositions and inflammatory cell infiltrate distinguish true, intravital-developed erosions from artificial epithelial denudation due to aggressive tissue handling. | |
| | Ulceration | Loss of epithelium in a localized area. | **3** |
| | | Extends beyond the basement membrane into deeper tissue layers. | |
| Architectural alterations | Hyperplasia | Often widespread and broad-based thickening of the mucosa. | **1** |
| | | Preserved polarity: The cell nuclei are located basally (above the basement membrane), apical cytoplasmic cap. | |
| | | Nuclei are enlarged but monomorphic and without significant atypia (no pronounced nuclear size variations, chromatin regularly distributed, no increased staining of the nuclei). | |
| | | Mitoses (as a sign of increased proliferative activity) are limited to the crypt bases (stem cell niche). | |

| | | | |
|---|---|---|---|
| | Low-grade dysplasia | Nuclei of the epithelial cells enlarged, elongated, and with increased staining intensity (hyperchromasia). | **2** |
| | | Palisade-like arrangement of the nuclei. | |
| | | Increased mitoses, also ascending (outside the crypt bases). | |
| | | Reduced mucin production (no / only very small goblet cells). | |
| | | Crypts are elongated and without irregular branching. | |
| | High-grade dysplasia | See low-grade dysplasia. Additionally: | **2** |
| | | Irregularly branching crypts. | |
| | | Stronger cytological atypia (enlarged hyperchromatic nuclei with prominent nucleoli, numerous mitoses, occasional necrosis). | |
| | Invasive adenocarcinoma | Same cytological features as high-grade dysplasia. | **3** |
| | | Invasive growth, defined by the spread of neoplastic cells below the lamina muscularis mucosae. | |
| | | Invasive cell nests are often surrounded by dense connective tissue (desmoplastic stroma). | |

**Supplemental Table 1:** Histopathological features and scoring criteria used to assess inflammatory cell infiltration, epithelial damage, and architectural alterations in sections of WT and $Cftr^{-/-}$ rat colons. Scoring criteria were adapted from Remke, et al., *Exp Mol Pathol* **2024**.

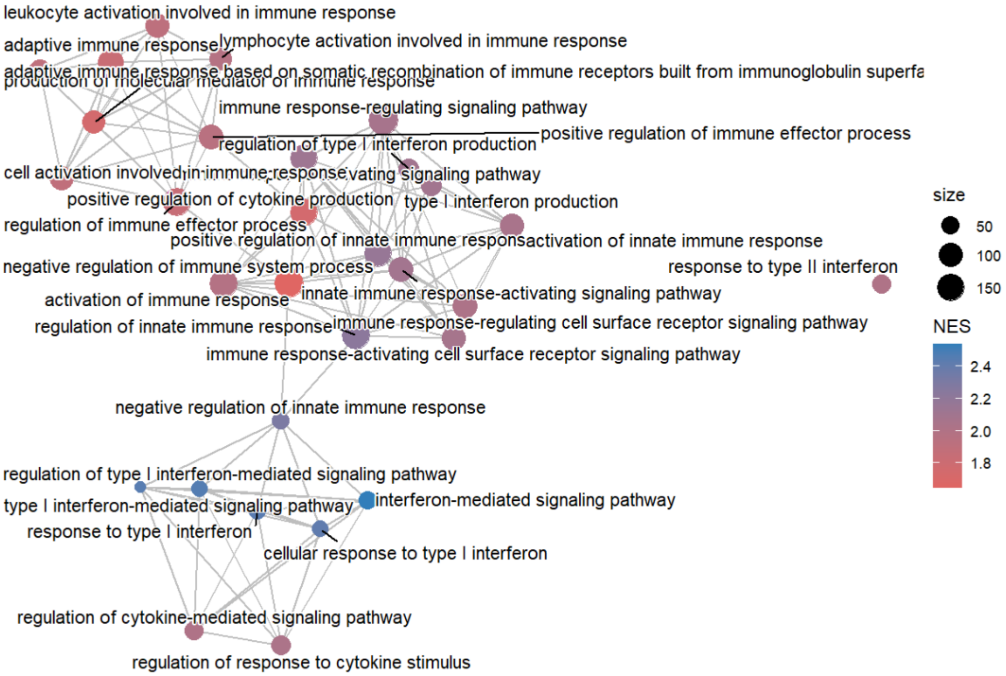


**Supplemental Figure 1. Network visualization of significantly enriched immune-related pathways in *Cftr*-deficient colons.** GSEA was performed on RNA-sequencing data from WT and $Cftr^{-/-}$ colons using GO Biological Process gene sets. Nodes represent significantly enriched pathways (adjusted $P < 0.05$), with node size proportional to gene set size and color indicating normalized enrichment score (NES). Edges indicate overlap between gene sets. Pathways related to innate immune activation, adaptive immune responses, cytokine signaling, and type I/II interferon responses formed highly interconnected clusters, supporting a broad inflammatory transcriptional signature in $Cftr^{-/-}$ colons.

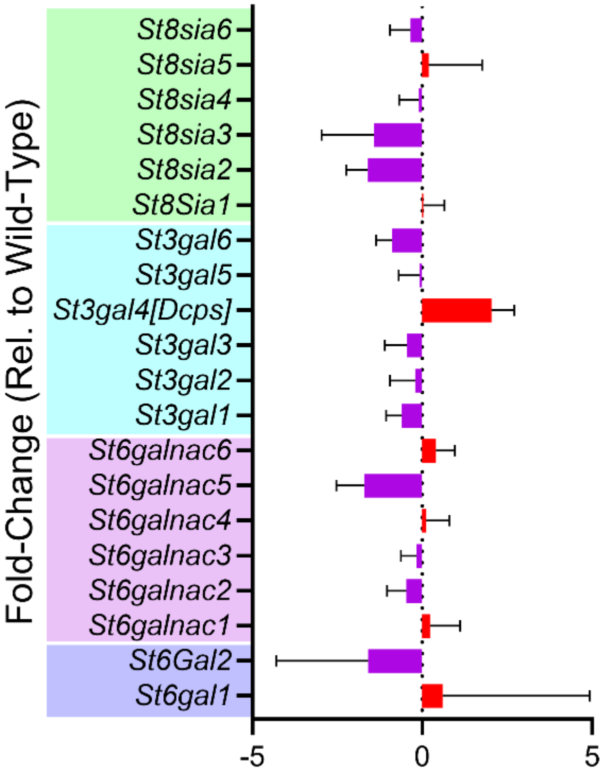


**Supplemental Figure 2. Differential expression of sialyltransferase genes in *Cftr*-deficient colons.** Normalized RNA-sequencing counts were analyzed using DESeq2 to determine differential expression of sialyltransferase genes in *Cftr*^-/-^ relative to WT colons. Bars represent log2(FC) in gene expression, where positive (red) and negative (purple) values indicate increased and decreased expression, respectively. Genes are grouped according to the *St8sia*, *St3gal*, *St6galnac*, and *St6gal* families. Error bars represent standard error.

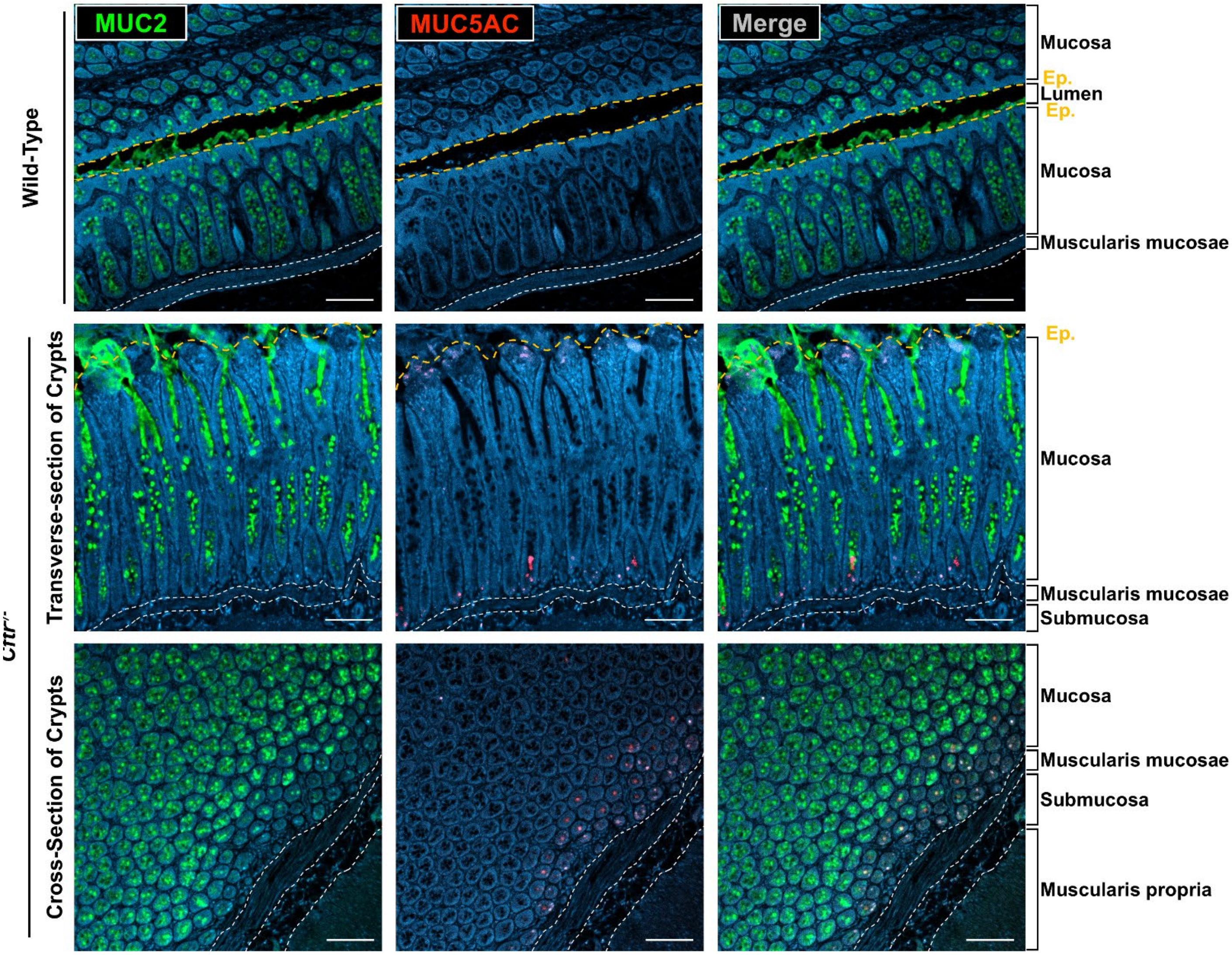


**Supplemental Figure 3. MUC5AC localizes to crypt-base goblet cells in $Cftr^{-/-}$ colons.** Representative immunofluorescence staining of colonic sections for MUC2 (green), MUC5AC (red), and nuclei (DAPI, blue) from WT and $Cftr^{-/-}$ rats. Transverse, and cross-sectional views of colonic crypts are shown. In WT colons, MUC2 expression was abundant throughout goblet cells and the luminal mucus layer, whereas MUC5AC staining was absent. In $Cftr^{-/-}$ colons, MUC5AC-positive goblet cells were observed throughout the crypt axis and were enriched near the crypt base adjacent to the submucosa. Dashed yellow lines indicate the epithelial surface, and dashed white lines indicate the muscularis mucosae. Scale bar in inset micrographs = 100 μm; magnification ×10. [**Ep.** = Epithelium]

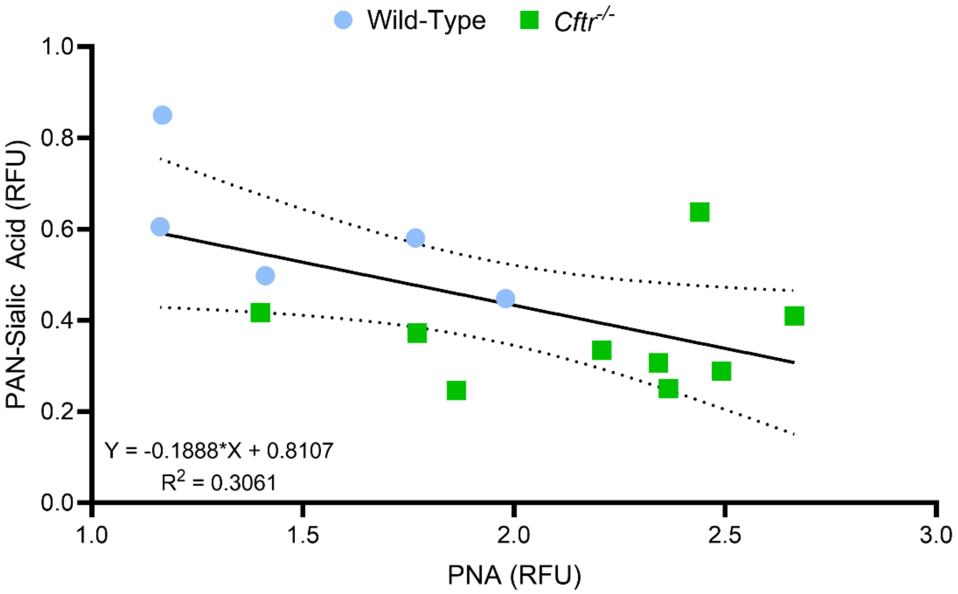



**Supplemental Figure 4. Reduced mucin sialylation is associated with increased PNA lectin binding in $Cftr^{-/-}$ colonic mucus.** PAN-sialic acid and PNA lectin fluorescence intensities were quantified from colonic sections and plotted for individual animals. WT animals are shown in blue and $Cftr^{-/-}$ animals in green. Linear regression demonstrated an inverse relationship between sialic acid abundance and PNA binding ($R^2$ = 0.3061), consistent with loss of terminal sialic acid residues resulting in increased accessibility of underlying galactose-containing O-glycans.

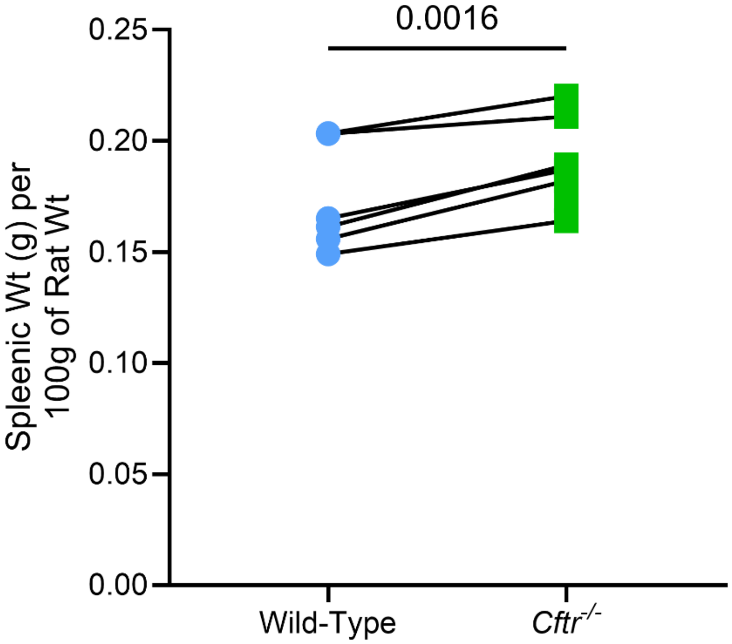


**Supplemental Figure 5. Increased spleen weight in $Cftr^{-/-}$ rats.** Spleen weights normalized to 100 g body weight are shown for sex-matched WT and $Cftr^{-/-}$ rats housed in the same cage. Lines connect paired animals used for statistical analysis. $Cftr^{-/-}$ rats displayed significantly greater spleen weights than WT controls. Statistical significance was determined by paired student’s t-test. *P < 0.05, **P < 0.01, **P < 0.001; NS, not significant.

**Supplemental Table 2. Differentially expressed genes in *Cftr*^-/-^ colons relative to WT controls.** Differential gene expression analysis was performed using DESeq2 (v1.48.2) on RNA-sequencing data obtained from WT and $Cftr^{-/-}$ colons. The table contains all significantly differentially expressed genes meeting the criteria of adjusted $P < 0.05$ and |log2(fold-change)| > 1. Reported values include gene symbol, Ensembl gene identifier, mean normalized expression, log2(fold-change), standard error, Wald statistic, raw *P* value, and adjusted *P* value.

**Supplemental Table 3. Relative abundance of amplicon sequence variants (ASVs) identified in WT and $Cftr^{-/-}$ colons.** ASV abundances derived from 16S rRNA gene sequencing of colonic mucus samples from WT and $Cftr^{-/-}$ rats. Taxonomic assignments are reported according to the GTDB classification and presented from domain to species level when available. Values represent the relative abundance of each ASV within individual samples.

**Supplemental Table 4. Gene set enrichment analysis of secretory, vesicular trafficking, and protein processing pathways in *Cftr*-deficient colons.** Gene set enrichment analysis (GSEA) was performed on RNA-sequencing data from $Cftr^{-/-}$ and WT colons using Gene Ontology Biological Process (GOBP) gene sets. The table lists significantly enriched pathways (adjusted $P < 0.05$) related to protein secretion, vesicular trafficking, Golgi organization, endoplasmic reticulum (ER) stress, and protein processing. Positive normalized enrichment scores (NES) indicate enrichment in $Cftr^{-/-}$ colons, whereas negative NES values indicate enrichment in WT colons. Gene set size (setSize), enrichment score (ES), normalized enrichment score (NES), nominal P value, adjusted P value, and q value are shown for each pathway.
